# Expansion of the tyrosine aminomutase family in grasses: Identification of tyrosine aminomutase activity in sorghum and rice phenylalanine ammonia-lyases

**DOI:** 10.64898/2026.11.28.769626

**Authors:** Shunta Sakamoto, Takanori Yoshikawa, Masaru Kobayashi, Naoko Yoshinaga, Yutaka Sato, Naoki Mori

## Abstract

We recently identified tyrosine aminomutases (TAMs), previously considered to be restricted to bacteria, in rice and maize as the enzymes responsible for (*R*)-β-tyrosine biosynthesis. In addition, we demonstrated that the grass TAMs evolved from the grass phenylalanine ammonia-lyases (PALs). These findings established the existence of a distinct plant TAM family and revealed the diversification of PAL-derived enzymes in grasses. However, the phylogenetic distribution, catalytic properties, and biological roles of grass TAMs, as well as their evolutionary relationship with aromatic amino acid biosynthesis, remain poorly understood. In this study, we identified two additional TAMs in sorghum and rice, characterized their enzymatic properties, and examine the tissue-specific expression of the corresponding genes. Transient expression in *Nicotiana benthamiana* demonstrated that the sorghum and rice TAM-like proteins identified in our previous study exhibit TAM activity and produce (*R*)-β-tyrosine. *In vitro* kinetic analyses of the purified recombinant proteins revealed that both enzymes exhibit TAM, TAL, and weak PAL activities. The corresponding genes were expressed exclusively in sorghum roots and rice leaves, respectively. This study expands the known distribution of TAMs in grasses and highlights the strong preference of grass TAMs for L-tyrosine among PAL-related enzymes. Along with previous reports, our results suggest potential roles for rice TAMs in defense against the brown planthopper and a possible evolutionary relationship between the TAM pathway and aromatic amino acid biosynthesis in grasses. These findings provide insights into the evolution of PAL-related enzymatic activities and substrate specificity in grasses and their potential biological significance.

## 1. Introduction

Phenylalanine ammonia-lyase (PAL) catalyzes the deamination of L-phenylalanine to *trans*-cinnamic acid and serves as a gateway enzyme linking primary and specialized metabolism in plants (Fig. 1; Koukol and Conn, 1961). The reaction depends on the electrophilic cofactor 3,5-dihydro-5-methylidene-4*H*-imidazol-4-one (MIO), which is generated through the autocatalytic cyclization and dehydration of a highly conserved alanine–serine–glycine (ASG) tripeptide motif (Calabrese et al., 2004; Ritter and Schulz, 2004; Schwede et al., 1999). Although the precise catalytic mechanism of PAL remains unclear, two key mechanisms have been proposed: an N–MIO intermediate pathway involving E1cB- or E2-type elimination and a Friedel–Crafts-type pathway involving electrophilic attack on the substrate’s aromatic ring (Pilbák et al., 2012; Poppe and Rétey, 2005; Schuster and Rétey, 1995). The resulting *trans*-cinnamic acid is hydroxylated by *trans*-cinnamic acid 4-hydroxylase (C4H) to produce *p*-coumaric acid (Russell and Conn, 1967), a central precursor for several phenylpropanoids, including coumarins, flavonoids, and lignin (Barros and Dixon, 2020). As the enzyme catalyzing the first committed step in the phenylpropanoid pathway, PAL plays a central role in plant specialized metabolism and is broadly conserved across land plants (Zhang and Liu, 2015). Plant PALs preferentially deaminate L-phenylalanine and exhibit much lower activity toward L-tyrosine. For instance, *Arabidopsis thaliana* PAL1 shows >10,000-fold greater catalytic efficiency toward L-phenylalanine than toward L-tyrosine (Watts et al., 2006).

**Fig. 1.**
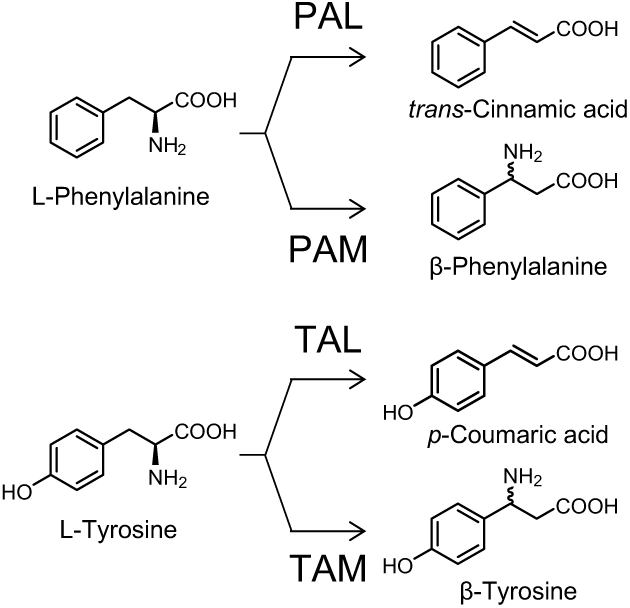
Schematic of the phenylalanine ammonia-lyase (PAL), phenylalanine aminomutase (PAM), tyrosine ammonia-lyase (TAL), and tyrosine aminomutase (TAM) pathways.

In addition to the aforementioned monofunctional PALs, grasses and their close relatives, including *Joinvillea ascendens* and *Ecdeiocolea monostachya*, possess bifunctional phenylalanine/tyrosine ammonia-lyases (PTALs; Barros et al., 2016; Hsieh et al., 2010; Jun et al., 2018; Rösler et al., 1997; Takeda-Kimura et al., 2026). These enzymes catalyze both the conversion of L-phenylalanine to *trans*-cinnamic acid and the conversion of L-tyrosine to *p*-coumaric acid (Fig. 1). The tyrosine ammonia-lyase (TAL) activity of PTALs provides a shorter route to *p*-coumaric acid biosynthesis by bypassing the C4H-catalyzed hydroxylation of *trans*-cinnamic acid, thereby providing an alternative route to downstream phenylpropanoids. In *Brachypodium distachyon*, PTAL-mediated TAL activity accounts for nearly half of total lignin deposition, highlighting its substantial contribution to grass physiology (Barros et al., 2016). A recent study demonstrated that bifunctional PTALs evolved through tandem duplication of a monofunctional *PAL* gene in the common ancestor of grasses and their close relatives (Takeda-Kimura et al., 2026). Furthermore, PTALs have been identified only in grasses and their close relatives. Thus, the evolution of PTALs in this lineage provides a distinctive example of PAL neofunctionalization in plants.

Tyrosine aminomutase (TAM) is another member of the MIO-dependent enzyme family (Turner, 2011). TAM catalyzes the conversion of L-tyrosine to β-tyrosine by transferring the amino group from the α-carbon to the adjacent β-carbon (Fig. 1). For many years, TAMs and β-tyrosine were considered to be restricted to bacteria, in which TAMs participate in the biosynthesis of several antibiotics, including C-1027, myxovalargin, and chondramides, produced by *Streptomyces globisporus*, *Myxococcus fulvus*, and *Chondromyces crocatus*, respectively (Christenson et al., 2003; Krug and Müller, 2009; Rachid et al., 2007). Previously, we performed metabolomic analysis to identify novel defensive compounds in rice (*Oryza sativa* L.) and unexpectedly identified (*R*)-β-tyrosine as a potential allelochemical together with its biosynthetic enzyme OsTAM1 (Yan et al., 2015). To our knowledge, this is the first report of TAM and β-tyrosine in plants. Furthermore, by screening 22 grass species, we identified (*R*)-β-tyrosine and ZmTAM1 in maize (*Zea mays* L.) (Sakamoto et al., 2026). In addition, phylogenetic analysis of monofunctional PALs, bifunctional PTALs, and TAMs from eight grass species including rice, maize, and sorghum (*Sorghum bicolor*), placed the TAM clade containing OsTAM1 and ZmTAM1 within the monofunctional PAL clade (Sakamoto et al., 2026). These findings suggest that grass TAMs evolved from grass PALs rather than from PTALs. These findings established the existence of a distinct plant TAM family and, together with the identification of PTALs, revealed the diversification of PAL-derived enzymes in grasses in terms of catalytic activity and substrate specificity.

Notably, the sorghum and rice PAL proteins encoded by *Sobic.001G160500* and *LOC_Os11g48110*, respectively (hereafter, non-italicized locus IDs refer to the corresponding protein products), also clustered within the TAM clade (Sakamoto et al., 2026). In addition, Sobic.001G160500 and LOC_Os11g48110 contain the diagnostic Tyr and Asn residues previously shown to be required for TAM activity in OsTAM1 and ZmTAM1 (Sakamoto et al., 2026; Walter et al., 2016b). These observations suggest that the corresponding proteins also exhibit TAM activity. However, their enzymatic functions have not been characterized in detail because neither sorghum nor *OsTAM1*-knockout rice accumulated significant amounts of (*R*)-β-tyrosine (Sakamoto et al., 2026; Xu et al., 2026; Yan et al., 2015). Therefore, their potential TAM activity may have remained unrecognized. Characterization of these proteins is essential for understanding the phylogenetic distribution, catalytic properties, and biological roles of TAMs in grasses. Therefore, in this study, we first transiently expressed the two proteins in *Nicotiana benthamiana* and demonstrated that both exhibited TAM activity with high enantioselectivity, producing (*R*)-β-tyrosine as the major product. Next, we performed *in vitro* kinetic analyses using purified recombinant proteins and found that both enzymes exhibited TAM and TAL activities as well as weak PAL activity. Furthermore, we examined the expression patterns and levels of the corresponding genes and found that *Sobic.001G160500* and *LOC_Os11g48110* were expressed exclusively in sorghum roots and rice leaves, respectively, although their expression levels were low. This study expands the known TAM family in grasses and demonstrates the pronounced substrate preference of grass TAMs for L-tyrosine. Along with previous reports, our results suggest a potential role for LOC_Os11g48110 in the (*R*)-β-tyrosine-mediated defense against brown planthoppers and a potential evolutionary relationship between the TAM pathway and aromatic amino acid biosynthesis in grasses. Overall, these findings provide key insight into the evolution of enzymatic activities and substrate specificity of PAL in grasses and their potential biological significance.

## 2. Results

### 2.1. Proteins encoded by Sobic.001G160500 and LOC_Os11g48110 exhibit TAM activity

Because the coding sequences (CDSs) of *Sobic.001G160500* and *LOC_Os11g48110* could not be obtained by reverse transcription polymerase chain reaction (PCR), we reconstructed them by overlap-extension PCR (OE-PCR) using two exons amplified from genomic DNA. To investigate whether the sorghum PAL Sobic.001G160500 and the rice PAL LOC_Os11g48110 possess TAM activity, we transiently expressed the corresponding genes in *N. benthamiana* using constructs driven by the CaMV 35S promoter and encoding a C-terminal 6×His tag. Western blotting was performed using an anti-His-tag antibody to confirm the expression of the recombinant proteins in transformed *N. benthamiana* leaves. Immunoreactive bands were detected slightly above 72 kDa, consistent with the predicted molecular masses of His-tagged Sobic.001G160500 (77.1 kDa) and LOC_Os11g48110 (76.3 kDa) (Fig. 2A). Subsequently, we analyzed metabolites in the transformed leaves by liquid chromatography–mass spectrometry (LC–MS) and detected a peak with a retention time of 6.0 min and an *m*/*z* value of 352, corresponding to the β-tyrosine standard (Fig. 2B). β-Tyrosine was not detected in control leaves expressing GFP and P19 (Fig. 2B). β-Phenylalanine, the product of phenylalanine aminomutase (PAM) activity (Fig. 1), was not detected in any samples, suggesting that neither enzyme exhibits detectable PAM activity. To determine the enantioselectivity of β-tyrosine production, we analyzed the stereochemistry of the accumulated β-tyrosine. As observed for OsTAM1 and ZmTAM1 (Sakamoto et al., 2026; Walter et al., 2016a; Yan et al., 2015), the transformed leaves accumulated predominantly (*R*)-β-tyrosine along with a small amount of (*S*)-β-tyrosine (Fig. 2C). The enantiomeric excess was 88% ± 6% for Sobic.001G160500 and 85% ± 4% for LOC_Os11g48110. These results demonstrate that Sobic.001G160500 and LOC_Os11g48110 possess TAM activity and catalyze the formation of (*R*)-β-tyrosine with high enantioselectivity. Therefore, we tentatively designated Sobic.001G160500 and LOC_Os11g48110 as SbTAM1 and OsTAM2, respectively.

**Fig. 2.**
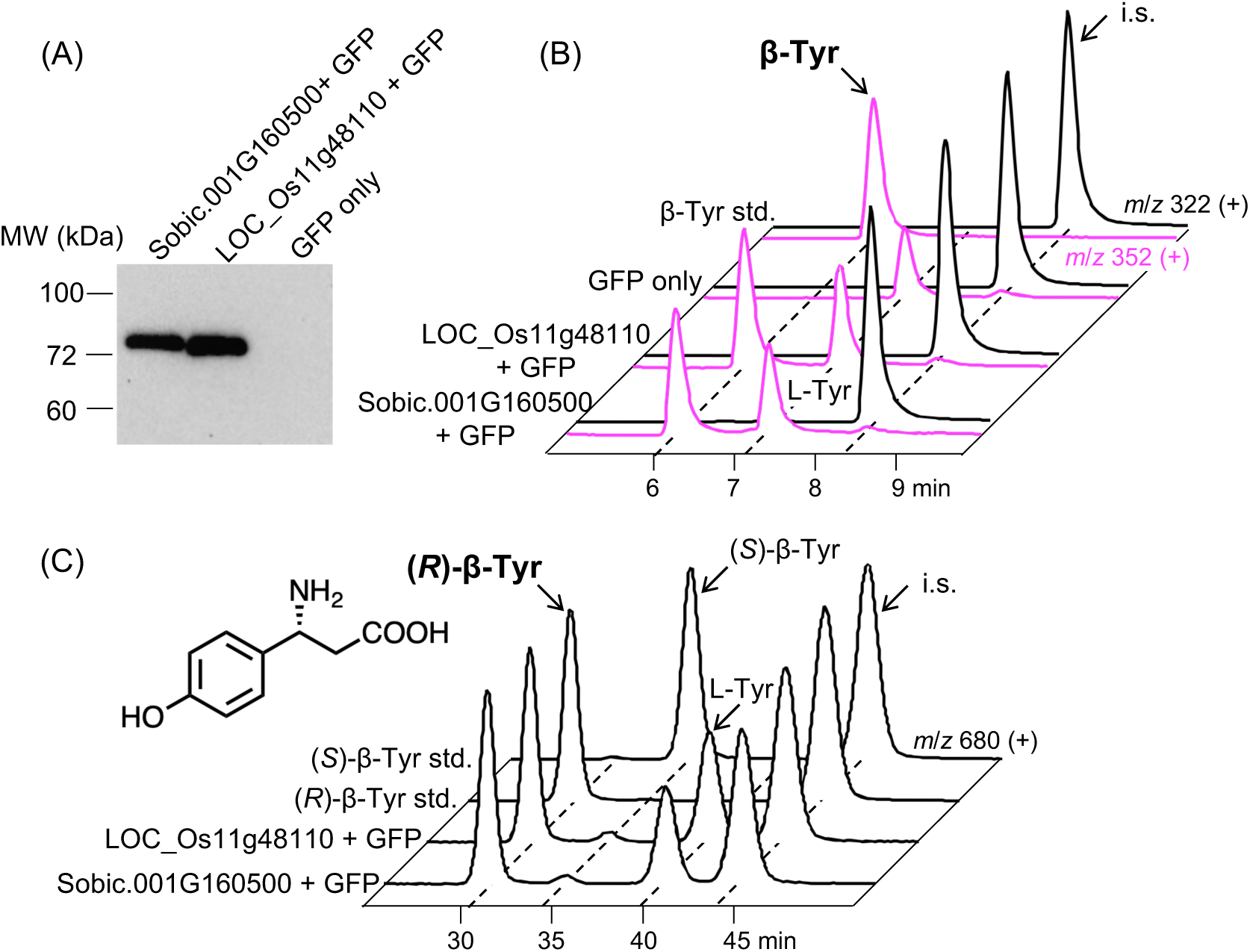
The sorghum phenylalanine ammonia-lyase (PAL) protein encoded by *Sobic.001G160500* and the rice PAL protein encoded by *LOC_Os11g48110* produce (*R*)-β-tyrosine. (A) Western blotting of protein extracts from tobacco leaves expressing *Sobic.001G160500*, *GFP*, and *P19*; *LOC_Os11g48110*, *GFP*, and *P19*; or *GFP* and *P19* (negative control). (B) Liquid chromatography–mass spectrometry (LC–MS) chromatograms of 6-aminoquinolyl-*N*-succinimidyl carbamate (AQC)-derivatized extracts from tobacco leaves expressing *Sobic.001G160500*, *GFP*, and *P19*; *LOC_Os11g48110*, *GFP*, and *P19*; or *GFP* and *P19* (negative control), together with a β-tyrosine standard. i.s., internal standard (AQC-derivatized D-2-phenylglycine). (C) LC–MS chromatograms of (*S*)-NIFE-derivatized extracts from tobacco leaves expressing *Sobic.001G160500*, *GFP*, and *P19* or *LOC_Os11g48110*, *GFP*, and *P19*, together with (*R*)- and (*S*)-β-tyrosine standards. (*S*)-NIFE reacts with both the amino and hydroxy groups of β-tyrosine, yielding diastereomeric derivatives. i.s., internal standard ((*S*)-NIFE-derivatized D-tyrosine). Analyses in (A–C) were performed using three biological replicates.

### 2.2. Enzymatic properties of SbTAM1 and OsTAM2

To characterize the enzymatic properties of SbTAM1 and OsTAM2, we purified the His-tagged enzymes from *N. benthamiana* leaves using a cobalt-affinity column (Fig. 3A–D). The purity of SbTAM1 and OsTAM2 was estimated to be 67% and 77%, respectively. We then performed *in vitro* enzymatic assays using 0.5 mM L-tyrosine as the substrate to characterize their TAM activities. Time-course assays demonstrated that β-tyrosine production increased linearly for up to 8 h for SbTAM1 (*R*^2^ = 0.9989) and 4 h for OsTAM2 (*R*^2^ = 0.9993) (Fig. 4A–D). Therefore, an incubation time of 4 h was selected for subsequent experiments with both enzymes. Next, we examined the temperature dependence of TAM activity over 20°C–60°C. The optimal temperatures for SbTAM1 and OsTAM2 were 40°C and 30°C, respectively (Fig. 4E, F). Considering that the optimal temperatures reported for OsTAM1 and ZmTAM1 are approximately 30°C (Sakamoto et al., 2026; Yan et al., 2015), SbTAM1 exhibited a relatively high optimal temperature among the grass TAM enzymes characterized to date. We also measured TAM activity over a pH range of 7.0–11.0. Both SbTAM1 and OsTAM2 exhibited optimal activity at pH 10.0 (Fig. 4G, H). This pH optimum was higher than that reported for ZmTAM1 (pH 9.0; Sakamoto et al., 2026) and intermediate between the two previously reported pH optima for OsTAM1 (pH 10.5, Yan et al., 2015; pH 9.0, Walter et al., 2016a).

**Fig. 3.**
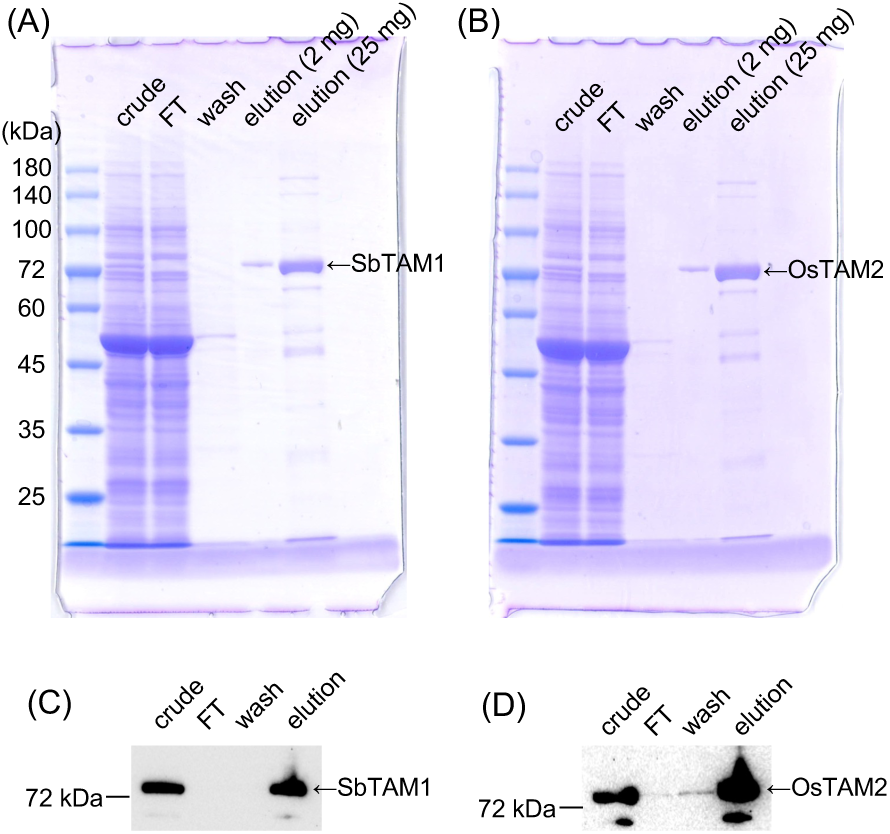
Purification of SbTAM1 and OsTAM2 using a HisTALON column. Coomassie brilliant blue (CBB)-stained sodium dodecyl sulfate–polyacrylamide gel electrophoresis (SDS–PAGE) gels showing (A) SbTAM1 and (B) OsTAM2 samples. The purity of SbTAM1 and OsTAM2 was estimated to be 67% and 77%, respectively, by densitometric analysis using ImageJ. Western blotting of (C) SbTAM1 and (D) OsTAM2 samples. Lane 1, crude extract equivalent to 2 mg fresh weight (FW) of tobacco tissue; lane 2, flow-through fraction; lane 3, wash fraction; lane 4, eluted fraction. Lanes 2–4 contained fractions corresponding to 2 mg FW of tobacco tissue. Lane 5 (CBB staining only), eluted fraction corresponding to 25 mg FW of tobacco tissue. FT, flow-through.

**Fig. 4.**
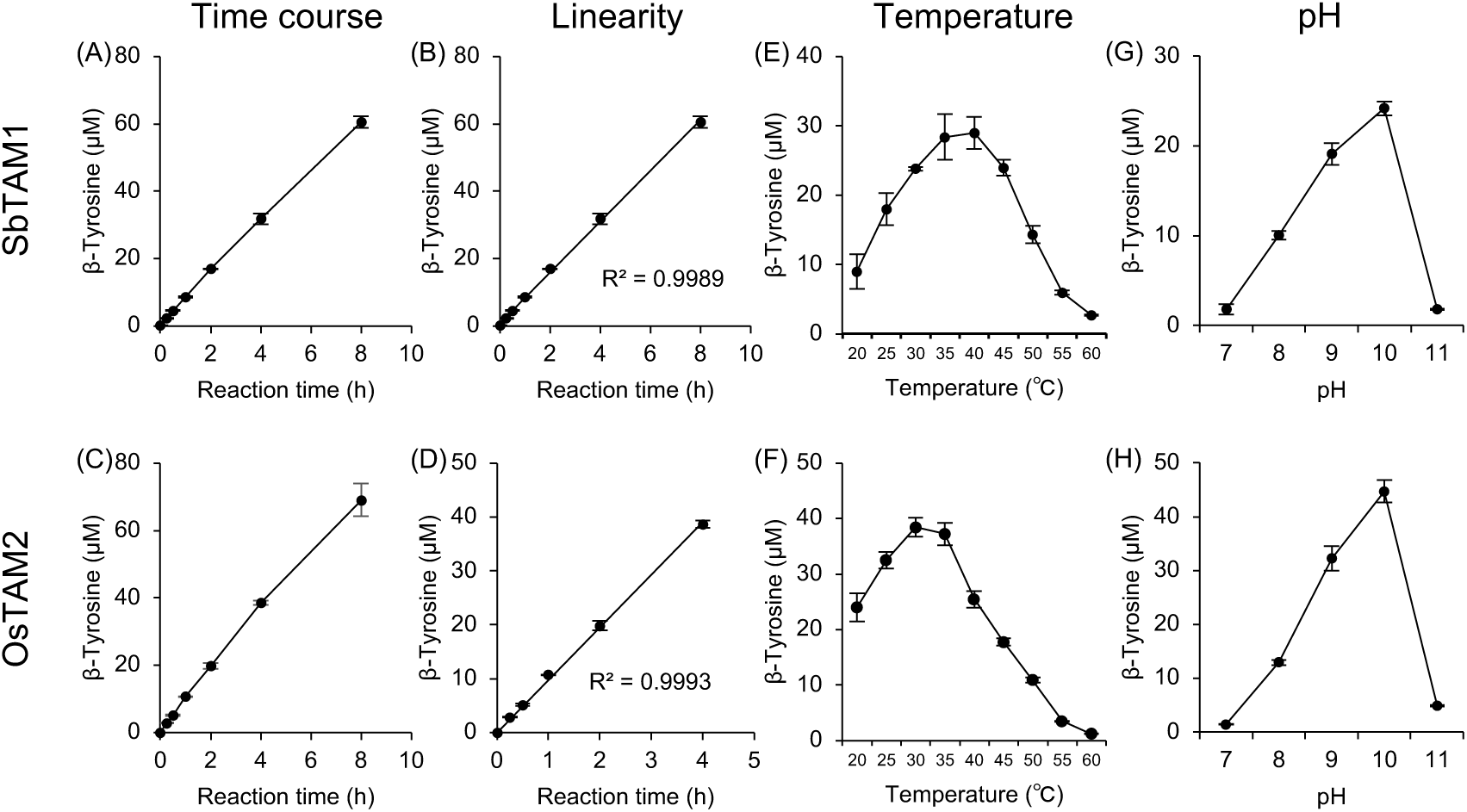
Enzymatic properties of SbTAM1 and OsTAM2. (A, B) Time courses of β-tyrosine formation by SbTAM1 (A) and OsTAM2 (B). (C, D) Linear regression analyses of β-tyrosine concentration as a function of reaction time for SbTAM1 (C) and OsTAM2 (D). (E, F) Effect of temperature for SbTAM1 (E) and OsTAM2 (F). (G, H) Effect of pH for SbTAM1 (G) and OsTAM2 (H). Data are presented as means ± standard deviation (*n* = 3).

### 2.3. SbTAM1 and OsTAM2 exhibit TAM, TAL, and PAL activities

To further characterize SbTAM1 and OsTAM2, we determined the kinetic parameters of their TAM activities. Based on our previous findings (Sakamoto et al., 2026), we used substrate concentrations ranging from 0.0313 to 2 mM. Before performing the kinetic analyses, we performed time-course assays at the lowest L-tyrosine concentration (0.0313 mM) to determine an appropriate incubation time. β-Tyrosine production increased linearly for up to 30 min for both SbTAM1 (*R*^2^ = 0.9990) and OsTAM2 (*R*^2^ = 0.9997) (Fig. 5A–D). Therefore, an incubation time of 30 min was selected for subsequent experiments. We then determined the kinetic parameters by fitting the data to the Michaelis–Menten equation. The catalytic efficiencies (*k*_cat_/*K*_m_) of the TAM activities were 0.34 ± 0.08 s⁻¹ mM⁻¹ for SbTAM1 and 0.31 ± 0.05 s⁻¹ mM⁻¹ for OsTAM2 (Fig. 5E, F and Table 1). Because OsTAM1 and ZmTAM1 exhibit PAL and TAL activities in addition to TAM activity (Sakamoto et al., 2026; Walter et al., 2016b), we determined the kinetic parameters of the PAL and TAL activities of SbTAM1 and OsTAM2. Both enzymes exhibited detectable PAL and TAL activities, as observed for OsTAM1 and ZmTAM1. The catalytic efficiencies of the PAL and TAL activities were 0.038 ± 0.006 and 0.58 ± 0.07 s^-1^ mM^-1^, respectively, for SbTAM1, and 0.022 ± 0.003 and 0.28 ± 0.03 s^-1^ mM^-1^, respectively, for OsTAM2 (Fig. 5G–J and Table 1). Consistent with the LC–MS results obtained using *N*. *benthamiana* leaves, PAM activity was not detected in assays of either SbTAM1 or OsTAM2 (Fig. 5K, L). To confirm that the observed activities were attributable to SbTAM1 and OsTAM2, we generated and purified mutant proteins carrying a Ser-to-Ala substitution in the MIO-forming ASG motif, namely, SbTAM1-S204A and OsTAM2-S194A, which served as negative controls (Fig. S1). This substitution has been reported to substantially impair PAL activity (Calabrese et al., 2004). We then performed enzymatic assays using the mutant enzyme preparations under the same conditions as those used for the wild-type enzymes. The mutant preparations exhibited markedly reduced TAM, TAL, and PAL activities (Fig. S2). Reliable kinetic parameters could not be determined because the residual activities were extremely low. These data demonstrate that the catalytic activities observed in the wild-type enzyme preparations were attributable primarily to SbTAM1 and OsTAM2. Collectively, these results indicate that SbTAM1 and OsTAM2 exhibit comparable TAM and TAL activities along with weak PAL activity. Notably, OsTAM1 exhibits TAM and TAL activities together with weak PAL and PAM activities, and ZmTAM1 exhibits TAM, PAL, and TAL activities in the descending order of catalytic efficiency (Sakamoto et al., 2026; Walter et al., 2016b). Collectively, these findings suggest that grass TAMs preferentially use L-tyrosine over L-phenylalanine as a substrate and can function as both aminomutases and ammonia-lyases when L-tyrosine is the substrate, whereas they predominantly function as ammonia-lyases when L-phenylalanine is the substrate.

**Fig. 5.**
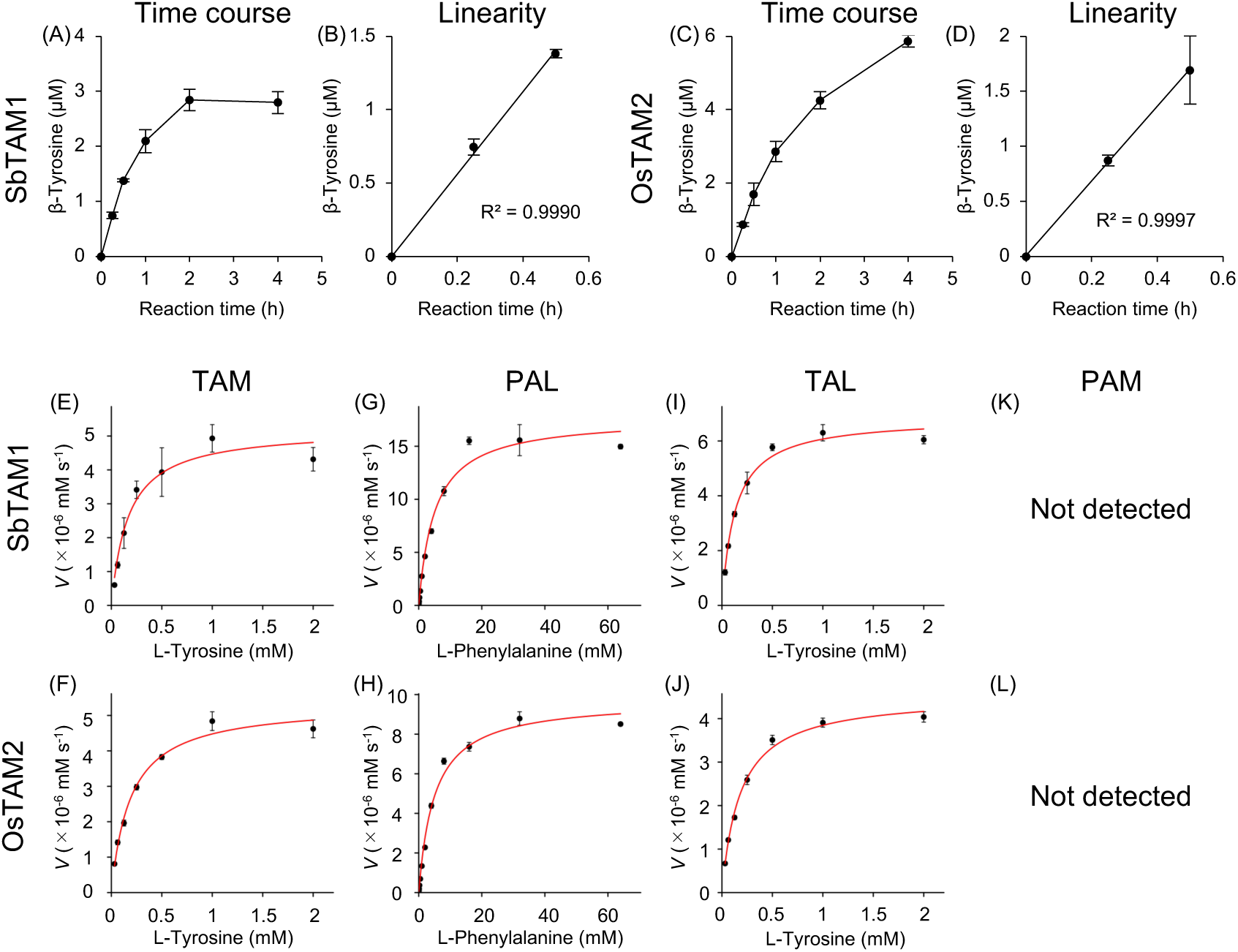
Time-course analyses and Michaelis–Menten kinetic characterization of SbTAM1 and OsTAM2. (A) Time course of β-tyrosine formation by SbTAM1. (B) Linear regression analysis of β-tyrosine concentration against reaction time for SbTAM1. (C) Time course of β-tyrosine formation by OsTAM2. (D) Linear regression analysis of β-tyrosine concentration against reaction time for OsTAM2. (E, F) Michaelis–Menten plots for the tyrosine aminomutase (TAM) activities of SbTAM1 (E) and OsTAM2 (F), respectively. (G, H) Michaelis–Menten plots for the phenylalanine ammonia-lyase (PAL) activities of SbTAM1 (G) and OsTAM2 (H), respectively. (I, J) Michaelis–Menten plots for the tyrosine ammonia-lyase (TAL) activities of SbTAM1 (I) and OsTAM2 (J), respectively. (K, L) Michaelis–Menten plots for the phenylalanine aminomutase (PAM) activities of SbTAM1 (K) and OsTAM2 (L), respectively. Initial reaction rates were measured at substrate concentrations ranging from 0.0313 to 2 mM for TAM, TAL, and PAM activities and from 0.0313 to 64 mM for PAL activity. The data were fitted to the Michaelis–Menten equation by nonlinear regression. Data are presented as means ± standard deviation (*n* = 3).

**Table 1.** Kinetic parameters of the tyrosine aminomutase (TAM), phenylalanine ammonia-lyase (PAL), and tyrosine ammonia-lyase (TAL) activities of SbTAM1 and OsTAM2.

| enzyme | activity | *K*<sub>m</sub> (mM)<sup>†</sup> | *V*<sub>max</sub> (×10<sup>-6</sup> mM s<sup>-1</sup>)<sup>†</sup> | *k*<sub>cat</sub> (s<sup>-1</sup>) | *k*<sub>cat</sub> /*K*<sub>m</sub> (s<sup>-1</sup> mM<sup>-1</sup>) |
|---|---|---|---|---|---|
| SbTAM1 | TAM | 0.17 ± 0.04 | 5.2 ± 0.4 | 0.057 ± 0.004 | 0.34 ± 0.08 |
|  | PAL | 5.1 ± 0.8 | 17.7 ± 0.8 | 0.194 ± 0.009 | 0.038 ± 0.006 |
|  | TAL | 0.13 ± 0.02 | 6.9 ± 0.2 | 0.075 ± 0.003 | 0.58 ± 0.07 |
|  | PAM | n.d. | n.d. | n.d. | n.d. |
| OsTAM2 | TAM | 0.19 ± 0.03 | 5.3 ± 0.2 | 0.060 ± 0.003 | 0.31 ± 0.05 |
|  | PAL | 5.0 ± 0.6 | 9.7 ± 0.3 | 0.110 ± 0.004 | 0.022 ± 0.003 |
|  | TAL | 0.18 ± 0.02 | 4.5 ± 0.1 | 0.051 ± 0.001 | 0.28 ± 0.03 |
|  | PAM | n.d. | n.d. | n.d. | n.d. |

† Standard errors were calculated from nonlinear regression. *K*<sub>m</sub>, the Michaelis constant; *V*<sub>max</sub>, the maximal reaction rate; *k*<sub>cat</sub>, the catalytic constant; *k*<sub>cat</sub>/*K*<sub>m</sub>, the catalytic efficiency; n.d., not detected.

### 2.4. TAM-specific amino acid residues

After the identification and characterization of two additional TAMs, we sought to identify amino acid residues associated with TAM activity through multiple-sequence alignment analysis. Thus, we reanalyzed the multiple-sequence alignment presented by Sakamoto et al. (2026), which included the protein sequences of 4 TAMs and 12 PALs from the sister clade (Fig. S3). This analysis identified 68 residues unique to the TAM sequences, including the four key residues previously reported in OsTAM1: T97 and F115 in the inner loop and Y125 and N446 in the active site (Attanayake et al., 2018; Sakamoto et al., 2026; Walter et al., 2016b). However, this analysis did not allow us to further narrow down the list of candidate residues.

### 2.5. SbTAM1 and OsTAM2 are expressed predominantly in sorghum roots and rice leaves, respectively

To understand the potential physiological roles of *SbTAM1* and *OsTAM2*, we investigated their expression levels and patterns in plants. For *SbTAM1*, we examined tissue-specific expression using publicly available data from Expression Atlas (Madrigal et al., 2026). Consistent with previous findings (Jun et al., 2018), *SbTAM1* expression was detected exclusively in roots (Fig. 6A). We also examined *OsTAM2* expression across 11 tissues such as leaf blades, leaf sheaths, roots, stems, inflorescences, anthers, pistils, paleae, ovaries, embryos, and endosperms and 3 developmental stages, such as vegetative, reproductive, and ripening, using RAP-DB (Kawahara et al., 2026). These data indicated that *OsTAM2* was expressed exclusively in leaf blades and leaf sheaths during the vegetative stage (https://rapdb.dna.naro.go.jp/locus/?name=Os11g0708900). These tissue– and developmental stage–specific expression patterns suggest that *SbTAM1* and *OsTAM2* have distinct physiological roles in sorghum roots and rice leaves, respectively. However, their expression levels were substantially lower than those of their paralogs including *PAL*-, *PTAL*-, and *TAM*-encoding genes (Fig. 6A, B). Consistent with these low expression levels, (*R*)-β-tyrosine was not detected in any of the three sorghum cultivars (Rio, Tx430, and Kouboushi) even after jasmonic acid (JA) treatment, which induces (*R*)-β-tyrosine accumulation in both rice and maize (Sakamoto et al., 2026; Yan et al., 2015) (Fig. 6C). Similarly, previous studies in rice have reported that (*R*)-β-tyrosine was almost undetectable in *OsTAM1*-knockout seedlings (Xu et al., 2026; Yan et al., 2015). These findings suggest that *SbTAM1* and *OsTAM2* are expressed at low levels under normal conditions and that *SbTAM1* expression also remains low under JA treatment.

**Fig. 6.**
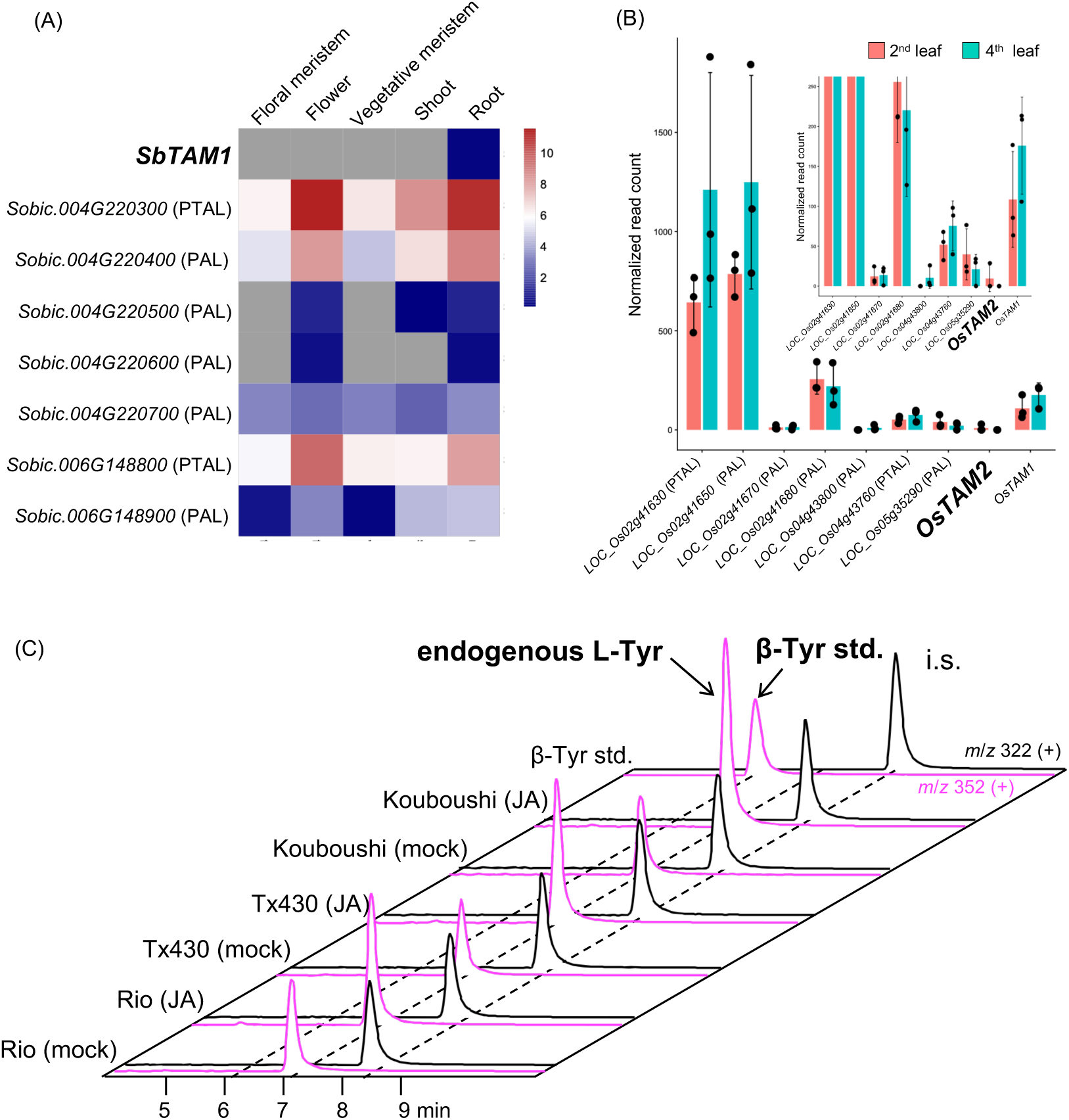
Expression profiles of *SbTAM1* and *OsTAM2* and analysis of β-tyrosine accumulation in sorghum seedlings. (A) Heatmap showing the expression levels of *SbTAM1*, *SbPAL*, and *SbPTAL* genes in different sorghum tissues. Data were obtained from the Expression Atlas database and are presented as transcripts per million (TPM; experiment accession: E-MTAB-3839). Expression levels are indicated by a color scale ranging from blue through white to red. Missing values are shown in gray. (B) Expression levels of *OsTAM2*, *OsPAL*, *OsPTAL*, and *OsTAM1* genes in the second (red bars) and fourth (blue bars) leaves of rice seedlings at the vegetative stage. Data are presented as means ± standard deviation (*n* = 3). The inset shows an enlarged view of the low-expression region (normalized read counts of 0–250). (C) Liquid chromatography–mass spectrometry (LC–MS) chromatograms of extracts from seedlings of three sorghum cultivars (Rio, Tx430, and Kouboushi), with or without jasmonic acid (JA) treatment, together with a β-tyrosine standard. i.s., internal standard (AQC-derivatized D-2-phenylglycine). This analysis was performed using two biological replicates.

## 3. Discussion

Since its discovery (Koukol and Conn, 1961), plant PAL has been extensively studied as an entry-point enzyme in phenylpropanoid metabolism (Zhang and Liu, 2015). Subsequently, a bifunctional PTAL was identified in maize (Rösler et al., 1997), and its physiological significance in grasses was later elucidated (Barros et al., 2016). More recently, we identified the TAM family in grasses and revealed its evolutionary trajectory (Sakamoto et al., 2026; Yan et al., 2015). In this study, we investigated the TAM activity of the sorghum PAL protein encoded by *Sobic.001G160500* and the rice PAL protein encoded by *LOC_Os11g48110*, both of which belong to the TAM clade (Sakamoto et al., 2026), and demonstrated that both enzymes exhibit TAM activity. Based on their phylogenetic positions and enzymatic activities, we propose designating Sobic.001G160500 and LOC_Os11g48110 as SbTAM1 and OsTAM2, respectively.

Similar to OsTAM1 and ZmTAM1 (Sakamoto et al., 2026; Walter et al., 2016b), SbTAM1 and OsTAM2 exhibited TAL and PAL activities in addition to TAM activity (Fig. 5 and Table 1). To date, the kinetic properties of bifunctional PTALs have been characterized in maize, *B. distachyon*, and sorghum, as well as in two close relatives of grasses, *E. monostachya* and *J. ascendens*. These studies reported TAL-to-PAL catalytic efficiency (*k*_cat_/*K*_m_) ratios of 1.2 for maize (Table S1; Rösler et al., 1997), 2.1 for Brachypodium (Table S1; Barros et al., 2016), 0.486 for sorghum (Table S1; Jun et al., 2018), 0.34 for *E. monostachya*, and 0.54 for *J. ascendens* (Table S1; Takeda-Kimura et al., 2026). Thus, the catalytic efficiency of TAL activity in grass PTALs is generally comparable to that of PAL activity and is, at most, approximately twice as high. In contrast, the TAL/PAL catalytic efficiency ratios for SbTAM1 and OsTAM2 were 15.3 and 12.7, respectively (Table S1), and a ratio of 78.7 was reported for OsTAM1 (Table S1; Walter et al., 2016b). Furthermore, grass TAMs convert L-tyrosine into β-tyrosine, and the TAM/PAL catalytic efficiency ratios for SbTAM1, OsTAM2, and OsTAM1 were 8.9, 14.1, and 231.5, respectively (Table S1; Walter et al., 2016b). With the exception of ZmTAM1, for which the TAL/PAL and TAM/PAL ratios were 0.45 and 1.6, respectively (Table S1; Sakamoto et al., 2026), these data suggest that grass TAMs generally exhibit a substantially stronger preference for L-tyrosine than bifunctional PTALs. Grass TAMs possess diagnostic Tyr and Asn residues in their active sites, which are proposed to facilitate L-tyrosine binding through hydrogen-bond formation with its hydroxyl group (Sakamoto et al., 2026; Walter et al., 2016b). Given that the His residue is the only residue reported to form a hydrogen bond with the hydroxyl group of L-tyrosine in PTALs (Jun et al., 2018), the Tyr and Asn residues may contribute to the stronger preference for L-tyrosine observed in TAMs.

We found that *OsTAM2* is expressed at low levels under normal conditions (Fig. 6B). Interestingly, a previous gene expression analysis showed that brown planthopper infestation induces the expression of *OsTAM2* (*OsPAL8*) in rice (He et al., 2020). The same study further demonstrated that overexpression of *OsTAM2* enhances brown planthopper resistance in rice by activating the phenylpropanoid biosynthetic pathway and increasing the accumulation of salicylic acid and lignin (He et al., 2020). However, the potential contribution of (*R*)-β-tyrosine to the observed resistance was not investigated in that study because the TAM activity of OsTAM2 had not yet been identified. In the present study, we demonstrated that OsTAM2 exhibits TAM activity and produces (*R*)-β-tyrosine (Fig. 2). In addition, a recent study showed that (*R*)-β-tyrosine stimulates phenylpropanoid biosynthesis by acting as a signaling cue, thereby increasing lignin accumulation and suppressing brown planthopper feeding through reinforcement of physical barriers (Xu et al., 2026). Collectively, these findings allow us to extend the hypothesis proposed by He et al. (2020) regarding the role of OsTAM2 (OsPAL8) in rice defense against the brown planthopper. Specifically, we hypothesize that brown planthopper infestation induces *OsTAM2* expression and subsequent (*R*)-β-tyrosine accumulation, thereby activating phenylpropanoid and lignin biosynthesis and contributing to resistance against the brown planthopper in rice. Given that (*R*)-β-tyrosine accumulates in young rice leaves through long-distance transport (Sakamoto et al., 2022), it may play a particularly important role in the defense of young leaves. Notably, the TAL and PAL activities of OsTAM2 may also directly contribute to phenylpropanoid and lignin biosynthesis by producing *p*-coumaric acid and *trans*-cinnamic acid, respectively (Table 1). For *SbTAM1*, its expression in sorghum roots led us to hypothesize that this gene may contribute to sorghum defense against the root-parasitic weed *Striga hermonthica*, because we previously demonstrated the growth-inhibitory activity of (*R*)-β-tyrosine against this weed (Sakamoto et al., 2026). However, (*R*)-β-tyrosine accumulation was not induced even by JA treatment, which has been shown to enhance plant resistance to *S. hermonthica* (Mutuku et al., 2015). This observation suggests that *SbTAM1* is unlikely to contribute to sorghum defense against parasitic weeds, at least through JA-induced (*R*)-β-tyrosine accumulation. Therefore, further studies are needed to elucidate the physiological role(s) of *SbTAM1* in sorghum.

The presence of a TAM pathway suggests that grasses requires greater amounts of L-tyrosine than plants lacking this pathway. Therefore, we focused on the evolution of the L-tyrosine biosynthetic pathway in grasses. Previous studies have reported the coordinated evolution of aromatic amino acid biosynthesis and the PTAL pathway in grasses (El-Azaz et al., 2023, 2025). This evolutionary process began in the common ancestor of Poales with the relaxation of feedback inhibition of arogenate dehydrogenase (TyrA), the terminal enzyme in the L-tyrosine biosynthetic pathway. Reduced sensitivity of TyrA to feedback inhibition may have allowed plants to sustain higher rates of L-tyrosine biosynthesis, thereby increasing L-tyrosine availability. This metabolic modification may have contributed to the evolution of PTALs in the common ancestor of grasses and their closely related nongrass graminid relatives, *J. ascendens* and *E. monostachya*, by increasing the availability of the precursor for the TAL reaction.

Interestingly, further changes in the regulation of aromatic amino acid biosynthesis occurred independently in the BOP and PACMAD grass clades after the emergence of the PTAL pathway. Specifically, in BOP grasses, 3-deoxy-D-arabino-heptulosonate 7-phosphate synthase (DHS), the entry-point enzyme of the shikimate pathway, evolved reduced sensitivity to feedback inhibition by arogenate, whereas in PACMAD grasses, TyrA underwent further deregulation. Notably, our previous phylogenetic analysis suggested that the TAM lineage emerges after the divergence of the PAL and PTAL lineages but before the split between the BOP and PACMAD grass clades (Sakamoto et al. 2026). These findings suggest that the TAM lineage, similar to the PTAL lineage, evolved after the relaxation of TyrA feedback inhibition but before the subsequent reduction in arogenate-mediated feedback inhibition of DHS in the BOP clade and further deregulation of TyrA in the PACMAD clade. Thus, the evolution of the TAM family may have been facilitated, at least in part, by increased L-tyrosine availability resulting from reduced feedback sensitivity of TyrA. In contrast, the emergence of the TAM pathway and its associated consumption of L-tyrosine may have increased the demand for L-tyrosine biosynthesis, potentially favoring the subsequent reduction in feedback inhibition of DHS and further deregulation of TyrA in BOP and PACMAD grasses, respectively. Overall, our findings extend the hypothesis proposed by El-Azaz et al. (2025) that increased L-tyrosine availability may have promoted the diversification of MIO-dependent enzymes and that this diversification, in turn, may have favored increased flux through the shikimate pathway to sustain the production of aromatic amino acids in grasses.

## 4. Conclusions

We identified two previously uncharacterized TAM enzymes, SbTAM1 and OsTAM2, and demonstrated that they exhibit TAM, TAL, and weak PAL activities. These findings expand the known TAM family in grasses and suggest that grass TAMs generally exhibit a stronger preference for L-tyrosine than PTAL enzymes characterized to date. Furthermore, we propose that, in addition to OsTAM1 (Xu et al., 2026), OsTAM2 may also contribute to rice defense against the brown planthopper through the production of (*R*)-β-tyrosine. We also propose that the TAM pathway may have evolved in coordination with upstream aromatic amino acid biosynthesis in grasses and their relatives. Overall, our findings provide insights into the evolution of PAL enzymatic activities and substrate specificity in grasses as well as the potential biological significance of these evolutionary changes. Further studies are needed to identify the amino acid residues that determine TAM activity and to understand the biological role(s) of SbTAM1 in sorghum.

## 5. Materials and methods

### 5.1. Plant materials and growth conditions

Seeds of the sorghum cultivars Rio (JP number: 43205), Tx430 (JP number: 44642), and Kouboushi (JP number: 228) were obtained from the NARO Genebank (Tsukuba, Japan). The seeds were germinated on filter paper at 30°C under a 16-h light/8-h dark photoperiod in a growth chamber (LPH-410S; Tokyo Rikakikai Co., Ltd., Tokyo, Japan). The seedlings were subsequently grown hydroponically in a 1,000-fold-diluted Hyponex solution (Hyponex Corp. Ltd., Osaka, Japan). For JA treatment, the seedlings were transferred to the same solution supplemented with 50 µM JA (Tokyo Chemical Industry Co., Ltd., Tokyo, Japan) and 0.02% DMSO. Control plants received 0.02 % DMSO alone. Rice seeds (*O. sativa* L. cv. Nipponbare) were collected from plants grown in paddy fields at Kyoto University. *N. benthamiana* plants were cultivated in H-150 nutrient soil (Yanmar Co., Ltd., Osaka, Japan) at 25°C under a 16-h light/8-h dark photoperiod for approximately 4 weeks. Tobacco seeds were harvested from mature plants.

### 5.2. Molecular cloning

Genomic DNA was extracted from sorghum (cv. Rio) leaves and rice (cv. Nipponbare) seeds using a TPS-based method (Sakamoto et al., 2024). The tissues were homogenized in 500 μL of TPS buffer (100 mM Tris-HCl, 10 mM EDTA, and 1 M KCl) using one or two 5-mm steel beads and a bead crusher (μT-12; TAITEC Corp., Saitama, Japan) at 3,200 strokes/min for 30–90 s. The homogenates were incubated at 72 °C for 30 min. Chloroform (500 μL) was then added, and the mixtures were thoroughly vortexed, kept on ice for 10 min, and centrifuged at 15,000 × g for 15 min at 4°C. An aliquot (400 μL) of the aqueous phase was combined with an equal volume of isopropanol to precipitate DNA. Following centrifugation at 15,000 × g for 10 min at 4°C, the DNA pellets were rinsed with 500 μL of 70% ethanol, air-dried for 2 min, and resuspended in distilled water. The CDSs of *Sobic.001G160500* and *LOC_Os11g48110* were confirmed using the Phytozome database (https://phytozome-next.jgi.doe.gov; Goodstein et al., 2012). Individual exons were amplified from sorghum or rice genomic DNA using KOD-Plus-Neo DNA Polymerase (Toyobo Co., Ltd., Osaka, Japan). Primers were designed to introduce 15-bp overlaps between adjacent exons (Table S2). The amplified exon fragments were assembled into full-length coding sequences by overlap-extension PCR (OE-PCR) using the outermost primer pairs (Table S2). A C-terminal 6×His tag was introduced during PCR amplification, and 14–18-bp sequences homologous to the ends of the pRI201-AN vector (Takara Bio Inc., Shiga, Japan) were added to facilitate In-Fusion cloning. The resulting PCR products were cloned into the pRI201-AN vector using the In-Fusion Cloning Kit (Takara Bio Inc.). The plasmid sequences were verified by whole-plasmid sequencing (Azenta Japan Corp., Tokyo, Japan). The verified plasmids were introduced into *Agrobacterium tumefaciens* strain GV3101 via heat-shock transformation. The resulting transformants were selected on lysogeny broth (LB) agar supplemented with rifampicin (25 µg/mL), kanamycin (50 µg/mL), and gentamicin (50 µg/mL).

Site-directed mutations were introduced into *Sobic.001G160500* and *LOC_Os11g48110* by inverse PCR followed by In-Fusion cloning. PCR was performed using the pRI201-AN vector harboring the wild-type *Sobic.001G160500* or *LOC_Os11g48110* sequence as the template and specific mutagenic primers (Table S2). The resulting point mutations were S204A (Ser204, TCC to GCC) in Sobic.001G160500 and S194A (Ser194, TCC to GCC) in LOC_Os11g48110. The integrity of all construct sequences was confirmed by whole-plasmid sequencing (Azenta Japan Corp.).

### 5.3. Transient expression in N. benthamiana

Positive Agrobacterium transformants were grown overnight at 25°C in LB liquid medium supplemented with the antibiotics described above. Cultures carrying *35Spro*:*TAM-like*, *35Spro:GFP*, and *35Spro:P19* constructs were mixed at a ratios of 1:1:2 (for western blot and LC–MS analyses) or 2:1:3 (for protein purification) and centrifuged at 5,000 × g for 10 min. The resulting pellets were washed with infiltration buffer (10 mM MES-NaOH and 10 mM MgCl₂) and resuspended in infiltration buffer supplemented with 150 µM acetosyringone (Tokyo Chemical Industry Co., Ltd.). The bacterial suspensions were adjusted to an OD₆₀₀ of 0.5, incubated for 2 h at room temperature in the dark, and infiltrated into the abaxial surfaces of *N. benthamiana* leaves. The infiltrated plants were maintained in the dark under high-humidity conditions at 25°C for 2 d and then transferred to a 16-h light/8-h dark photoperiod for an additional 3 d.

### 5.4. Western blot and LC–MS analyses of N. benthamiana

Tobacco leaves were flash-frozen in liquid nitrogen and ground into a fine powder at 1,800 strokes/min for 30 s using two 5-mm steel balls. The resulting powder was divided into aliquots for LC–MS and western blot analyses. For LC–MS analysis, metabolites were extracted using 3 μL/mg fresh weight (FW) of 80 % MeOH, followed by centrifugation at 5,000 × g for 5 min. The supernatants were subjected to either 6-aminoquinolyl-*N*-succinimidyl carbamate (AQC) derivatization or (*S*)-NIFE derivatization. For AQC derivatization, 10 μL of the supernatant was mixed with 10 µL of 50 μM D-2-phenylglycine (internal standard; Tokyo Chemical Industry Co., Ltd.), 60 μL of 200 mM borate buffer (pH 8.95), and 20 μL of AQC solution (3 mg/mL in acetonitrile), followed by incubation at 56°C for 10 min. AQC was prepared as described by Sakamoto et al. (2026). The reaction mixture was mixed with 50 μL of acetonitrile and applied to a Monospin C18 column (GL Sciences, Tokyo, Japan). The column was centrifuged at 5,000 × g for 1 min, followed by elution with an additional 50 μL of 50 % acetonitrile. The flow-through and eluate were combined (200 µL total). For (*S*)-NIFE derivatization, 100 µL of the supernatant was dried in a centrifugal evaporator (CVE-2000; Tokyo Rikakikai Co., Ltd.), reconstituted in 5% MeOH, and applied to a Monospin column. The flow-through fraction was evaporated to dryness and resuspended in a mixture of 35 µL of saturated sodium tetraborate and 50 µL of 20 µM D-tyrosine (internal standard; Nacalai Tesque Inc., Kyoto, Japan). The solution was mixed with 50 µL of (*S*)-NIFE solution (2.5 mg/mL in acetonitrile; Santa Cruz Biotechnology, Santa Cruz, CA), incubated at room temperature for 10 min, and quenched with 25 µL of 2 M HCl. The reaction mixture was mixed with 240 µL of 50% acetonitrile. Both the AQC- and (*S*)-NIFE-derivatized samples were filtered through a 0.45-μm syringe filter (DISMIC-13HP; Toyo Roshi Co., Ltd., Tokyo, Japan) and subjected to LC–MS analysis using a 1-μL injection volume (see Section 5.9, “Chemical analysis,” for details). For western blot analysis, the remaining powder was extracted using 2 µL/mg FW of 2× sodium dodecyl sulfate (SDS) sample buffer (4% SDS, 20% glycerol, 200 mM dithiothreitol, 100 mM Tris-HCl, pH 6.8, and 0.1 g/L bromophenol blue), heated at 100℃ for 5 min, and centrifuged at 12,000 × g for 5 min. A 1-µL aliquot of the supernatant was then subjected to western blot analysis (see Section 5.8, “Protein analysis,” for details).

### 5.5. Protein purification and in vitro enzymatic assays

Flash-frozen tobacco leaves were crushed using a mortar and pestle and extracted with 3 mL/g FW of extraction buffer (pH 8.0) containing 50 mM Tris-HCl, 5 % (v/v) glycerol, 0.3 M NaCl, 10 mM β-mercaptoethanol (Nacalai Tesque Inc.), and 1 mM phenylmethylsulfonyl fluoride (Nacalai Tesque Inc.), and 1× EDTA-free Protease Inhibitor Cocktail (Nacalai Tesque Inc.). The homogenate was centrifuged at 15,000 × g for 15 min at 4℃, and the supernatant was concentrated using Amicon® Ultra 15-mL 10-kDa centrifugal filters (Merck Millipore, Burlington, MA) at 5,000 × g for 40 min at 4°C. The buffer was then exchanged for wash buffer (50 mM Tris-HCl, 5 % glycerol, 0.3 M NaCl, and 10 mM imidazole, pH 8.0), and the resulting solution was applied to a HisTALON Gravity Column (Takara Bio Inc.). The column was washed with 20 mL of wash buffer, and the proteins were eluted with 5 mL of elution buffer (50 mM Tris-HCl, pH 8.0, 5% glycerol, 0.3 M NaCl, and 250 mM imidazole). For desalting, 2.5 mL of the protein fractions was applied to a PD-10 column (Cytiva). The column was washed with 2.5 mL of assay buffer (50 mM Tris-HCl, pH 9.0, 5% glycerol, and 0.3 M NaCl), and the proteins were eluted with 3.5 mL of the same buffer. A 0.5-mL aliquot of the eluate was concentrated using Amicon® Ultra 0.5-mL 10 kDa centrifugal filters (Merck Millipore) at 14,000 × g for 10 min at 4°C. Protein concentrations were determined using Protein Assay CBB Solution (Nacalai Tesque Inc.), using bovine serum albumin (Nacalai Tesque Inc.) as the standard.

For time-course analysis, reactions were performed in assay buffer (pH 9.0) containing 0.5 mM L-tyrosine and either 0.028 µg/µL SbTAM1 or 0.027 µg/µL OsTAM2 at 30°C for 0, 0.25, 0.5, 1, 2, 4, or 8 h. Temperature dependence was evaluated under the same conditions, with incubation for 4 h at 20, 25, 30, 35, 40, 45, 50, 55, or 60°C. To examine the effect of pH, reactions were performed for 4 h at 30°C in 50 mM Tris-HCl buffer (pH 7.0, 8.0, or 9.0) or 50 mM 3-(cyclohexylamino)-1-propanesulfonic acid (CAPS)-NaOH buffer (pH 10.0 or 11.0), each supplemented with 5% glycerol and 0.3 M NaCl. The total reaction volume was 20 µL. Kinetic analyses were performed using L-phenylalanine or L-tyrosine as substrates. Reactions were conducted in a total volume of 50 µL containing L-phenylalanine at concentrations of 0.0313, 0.0625, 0.125, 0.25, 0.5, 1, 2, 4, 8, 16, 32, or 64 mM, or L-tyrosine at concentrations of 0.0313, 0.0625, 0.125, 0.25, 0.5, 1, or 2 mM, in assay buffer. For SbTAM1, reactions were performed at pH 10.0 using 0.028 µg/µL enzyme for 30 min at 40°C, whereas for OsTAM2, reactions were performed at pH 10.0 using 0.027 µg/µL enzyme for 30 min at 30°C. In all assays, the reactions were stopped by adding 10% (v/v) 6 N HCl. The mixtures were centrifuged at 15,000 × g for 15 min, and the supernatants were neutralized using 10% (v/v) 6 N NaOH.

For amino acid analysis, 20 µL of each neutralized sample was mixed with 50 μL of borate buffer and 10 µL of 50 µM D-2-phenylglycine, followed by derivatization with 20 µL of AQC. The derivatized samples (100 µL) were diluted with an equal volume of 50% acetonitrile, passed through a syringe filter, and analyzed by LC–MS using 2-µL injections. For phenylpropanoid analysis, 40 µL of the neutralized sample was mixed with 4.44 μL of 100 ng/µL 3,4-dimethoxycinnamic acid (Sigma-Aldrich, St. Louis, MO) as an internal standard, followed by centrifugation at 15,000 × g for 15 min. Subsequently, 20 µL of the supernatant was subjected to liquid chromatography–photodiode array (LC–PDA) analysis. Enzyme kinetic parameters were determined by fitting the data to the Michaelis–Menten equation using the nls function in R (version 4.4.1).

### 5.6. Gene expression profiles of PAL genes

Expression levels of eight sorghum *PAL* genes across five organs were obtained from the EMBL-EBI Expression Atlas (Madrigal et al., 2026) as transcripts per million (TPM) values (experiment accession: E-MTAB-3839). The expression values were transformed using log2(TPM + 1) and visualized as a heatmap using the R package pheatmap (v1.0.13). For rice *PAL* genes, the RNA-sequencing data were obtained from the DDBJ under BioProject accession PRJDB19723 (Koyama et al., 2025). Read quality was assessed using Fastp v0.23.2. The preprocessed reads were mapped to the reference Nipponbare genome sequence (IRGSP-1.0_genome.fasta) using HISAT2 v2.2.1. The number of reads mapped to each gene was determined based on gene annotation data downloaded from RAD-BP (vIRGSP-1.0 2021-11-11) using featureCounts (Subread v2.0.1). Read counts were normalized using the default settings of DESeq2 v1.40.2.

### 5.7. LC–MS analysis of sorghum seedlings

Sorghum roots were homogenized in 3 μL/mg FW of 80 % MeOH containing 50 μM D-2-phenylglycine using a 5-mm steel ball at 1,800–2,000 strokes/min until the tissues were completely homogenized. After centrifugation at 5,000 × g for 5 min, 10 μL of the supernatant was mixed with 70 μL of 200 mM borate buffer (pH 8.95) and 20 μL of AQC solution (3 mg/mL in acetonitrile) for AQC derivatization. The subsequent procedures were the same as those used for the *N. benthamiana* samples.

### 5.8. Protein analysis

Sodium dodecyl sulfate–polyacrylamide gel electrophoresis (SDS-PAGE) was performed using 10% polyacrylamide gels (Atto Co., Ltd., Tokyo, Japan). Coomassie Brilliant Blue (CBB) staining was performed using Quick CBB (Wako Pure Chemical Industries, Ltd.). Protein purity was assessed using ImageJ software. Gel images (600 dpi) were converted to 8-bit grayscale, and background correction was performed using the rolling-ball algorithm with a radius of 50.0 pixels. Band intensities were quantified using the Gel Analyzer function.

For western blotting, proteins were transferred to a polyvinylidene fluoride membrane (Atto Co., Ltd.) at 70–140 mA for 1 h. The membrane was blocked using Blocking One (Nacalai Tesque Inc.) for 1 h and incubated with a mouse anti-His-tag monoclonal antibody (Medical & Biological Laboratories Co., Ltd., Nagoya, Japan) diluted at 1:5,000 in Can Get Signal Solution 1 (Toyobo Co., Ltd.) for 1 h. After three washes of 5 min each with phosphate-buffered saline with Tween 20 (PBS-T) buffer (137 mM NaCl, 2.68 mM KCl, 10 mM Na2HPO4, 2 mM KH2PO4, and 0.05% [v/v] polyoxyethylene [20] sorbitan monolaurate, pH 7.4), the membrane was incubated for 1 h with an horseradish peroxidase–conjugated goat anti-mouse IgG antibody (Nacalai Tesque Inc.) diluted at 1:20,000 in Can Get Signal Solution 2 (Toyobo Co., Ltd.). The membrane was washed three times with PBS-T buffer. Immunoreactive bands were detected using Chemi-Lumi One L (Nacalai Tesque Inc.) and visualized using a ChemiDoc Touch imaging system (Bio-Rad Laboratories Inc., Hercules, CA).

### 5.9. Chemical analysis

LC–PDA analysis was performed using a Prominence HPLC system (LC-20AD pump, SIL-20AC HT autosampler, CTO-20AC column oven, and SPD-20A PDA detector; Shimadzu Co., Ltd., Kyoto, Japan). Separation was performed on a reversed-phase column (Mightysil RP-18 GP, 50 × 2.0 mm internal diameter (i.d.); Kanto Chemical Co., Inc., Tokyo, Japan) maintained at 40°C with a flow rate of 0.2 mL/min. The mobile phase consisted of solvent A (water containing 0.1% [v/v] formic acid) and solvent B (acetonitrile containing 0.1% [v/v] formic acid). The gradient was 1% B for 0–2 min, followed by a linear increase from 1% to 65% B over 2–15 min.

LC–MS analysis was performed using an LCMS-2020 (Shimadzu Co., Ltd. , Kyoto, Japan) coupled to a Prominence HPLC system in positive electrospray ionization mode. For the analysis of AQC-derivatized samples, the LC conditions were identical to those used for LC–PDA analysis, except that the mobile phase was run with a 3%–30% B gradient over 10 min. For the analysis of (*S*)-NIFE-derivatized samples, a reversed-phase column (Mightysil RP-18 GP 100 × 2.0 mm i.d.; Kanto Chemical Co., Inc.) was maintained at 40℃ and eluted at a flow rate of 0.2 mL/min using an isocratic mobile phase consisting of 35% acetonitrile in water containing 0.1% (v/v) formic acid. The MS was operated in selected ion monitoring mode using the following *m*/*z* values: 352 for AQC-derivatized β-tyrosine, 336 for AQC-derivatized β-phenylalanine, 322 for AQC-derivatized D-2-phenylglycine, and 680 for (*S*)-NIFE-derivatized tyrosine derivatives. The other MS parameters were as follows: nebulizer gas flow rate, 1.5 L/min; drying gas flow rate, 15 L/min, detector voltage, 1.45–1.5 kV; heat block temperature, 200°C; and desolvation line temperature, 250°C.

## CRediT authorship contribution statement

**Shunta Sakamoto**: Conceptualization, Funding acquisition, Investigation, Methodology, Validation, Visualization, Writing – original draft. **Takanori Yoshikawa**: Methodology, Investigation, Writing – original draft. **Masaru Kobayashi**: Methodology, Resources. **Naoko Yoshinaga**: Resources. **Yutaka Sato**: Conceptualization, Supervision. **Naoki Mori**: Conceptualization, Project administration, Supervision, Writing – review and editing.

## Acknowledgments

This work was supported by a Grant-in-Aid for JSPS Fellows (22J23407) and the NARO Genebank Project, Japan. The authors would like to thank Enago (www.enago.jp) for the English language review.

---

**Figure S1.**
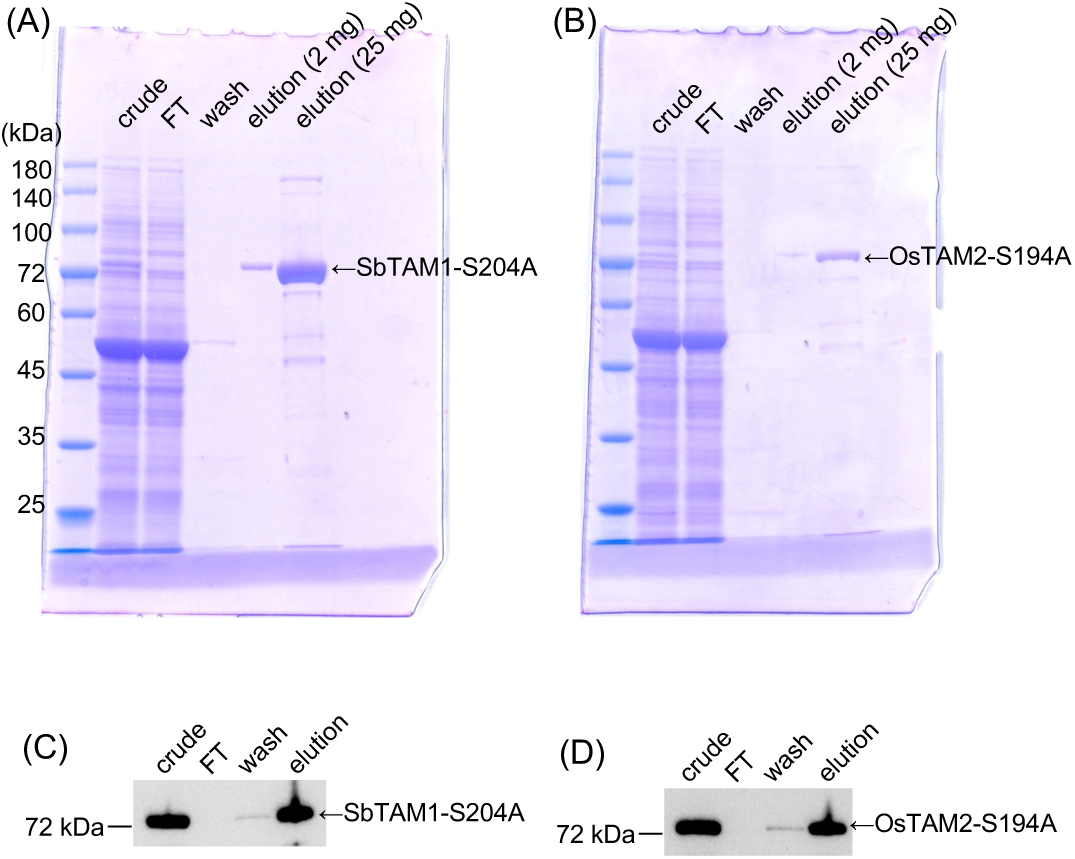
Purification of SbTAM1-S204A and OsTAM2-S194A using a HisTALON column. Coomassie brilliant blue (CBB)-stained sodium dodecyl sulfate–polyacrylamide gel electrophoresis (SDS–PAGE) gels showing (A) SbTAM1-S204A and (B) OsTAM2-S194A samples. The purity of SbTAM1-S204A and OsTAM2-S194A was estimated to be 76% and 73%, respectively, by densitometric analysis using ImageJ. Lane 1, crude extract equivalent to 2 mg fresh weight (FW) of tobacco tissue; lane 2, flow-through fraction; lane 3, wash fraction; lane 4, eluted fraction. Lanes 2–4 contained fractions corresponding to 2 mg FW of tobacco tissue. Lane 5, eluted fraction corresponding to 25 mg FW of tobacco tissue. Western blotting of (C) SbTAM1-S204A and (D) OsTAM2-S194A samples. Lanes 1–4 contained fractions corresponding to 1 mg FW of tobacco tissue. FT, flow-through.

**Figure S2.**
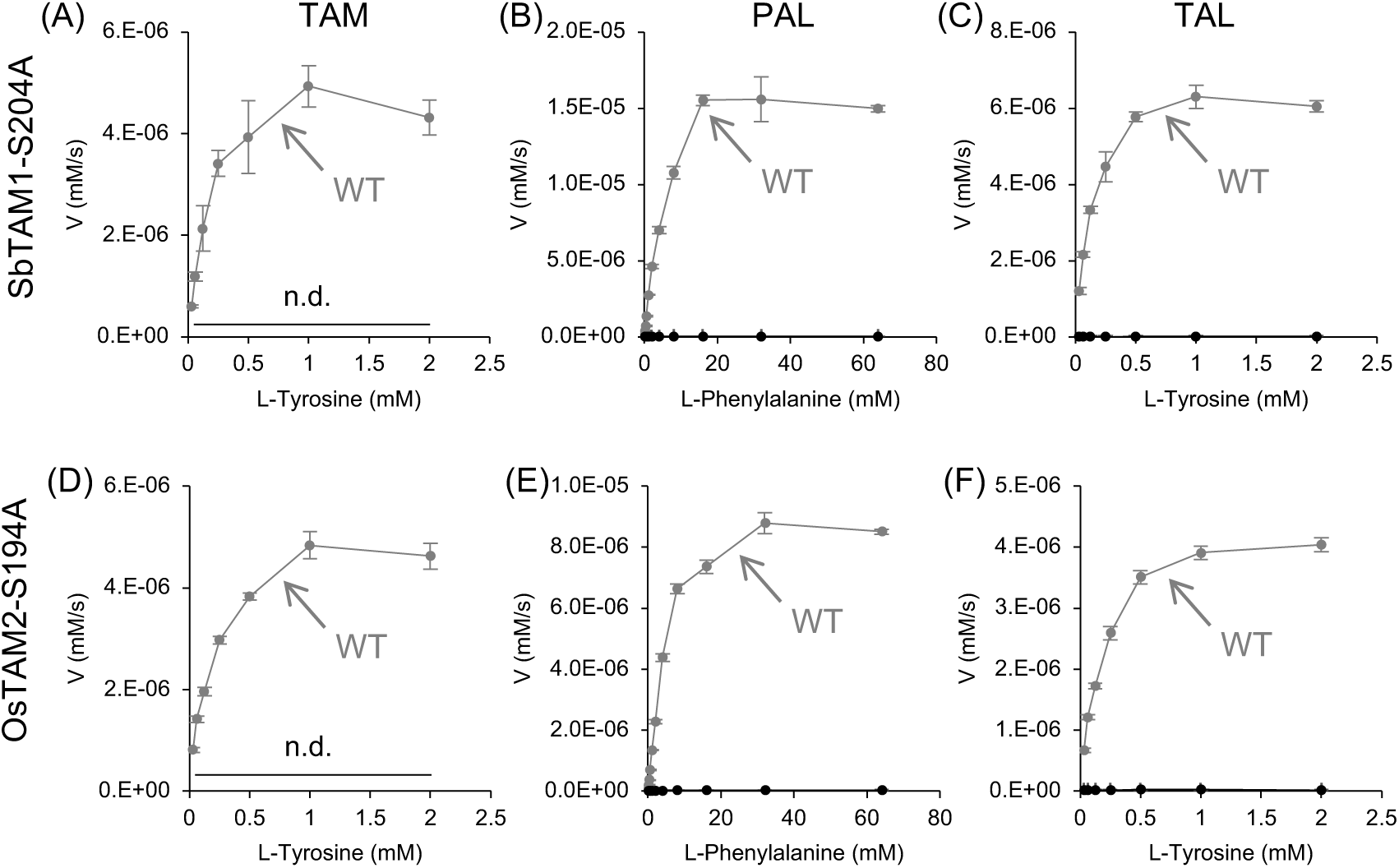
The SbTAM1-S204A and OsTAM2-S194A enzyme preparations showed no detectable tyrosine aminomutase (TAM) activity and markedly reduced phenylalanine ammonia-lyase (PAL) and tyrosine ammonia-lyase (TAL) activities. (A–C) TAM, PAL, and TAL activities, respectively, of SbTAM1-S204A. (D–F) TAM, PAL, and TAL activities, respectively, of OsTAM2-S194A. Activities of the mutant enzymes are indicated by black lines, and those of the corresponding wild-type enzymes are indicated by gray lines. Data are presented as means ± standard deviation (*n* = 3).

**Figure S3.**
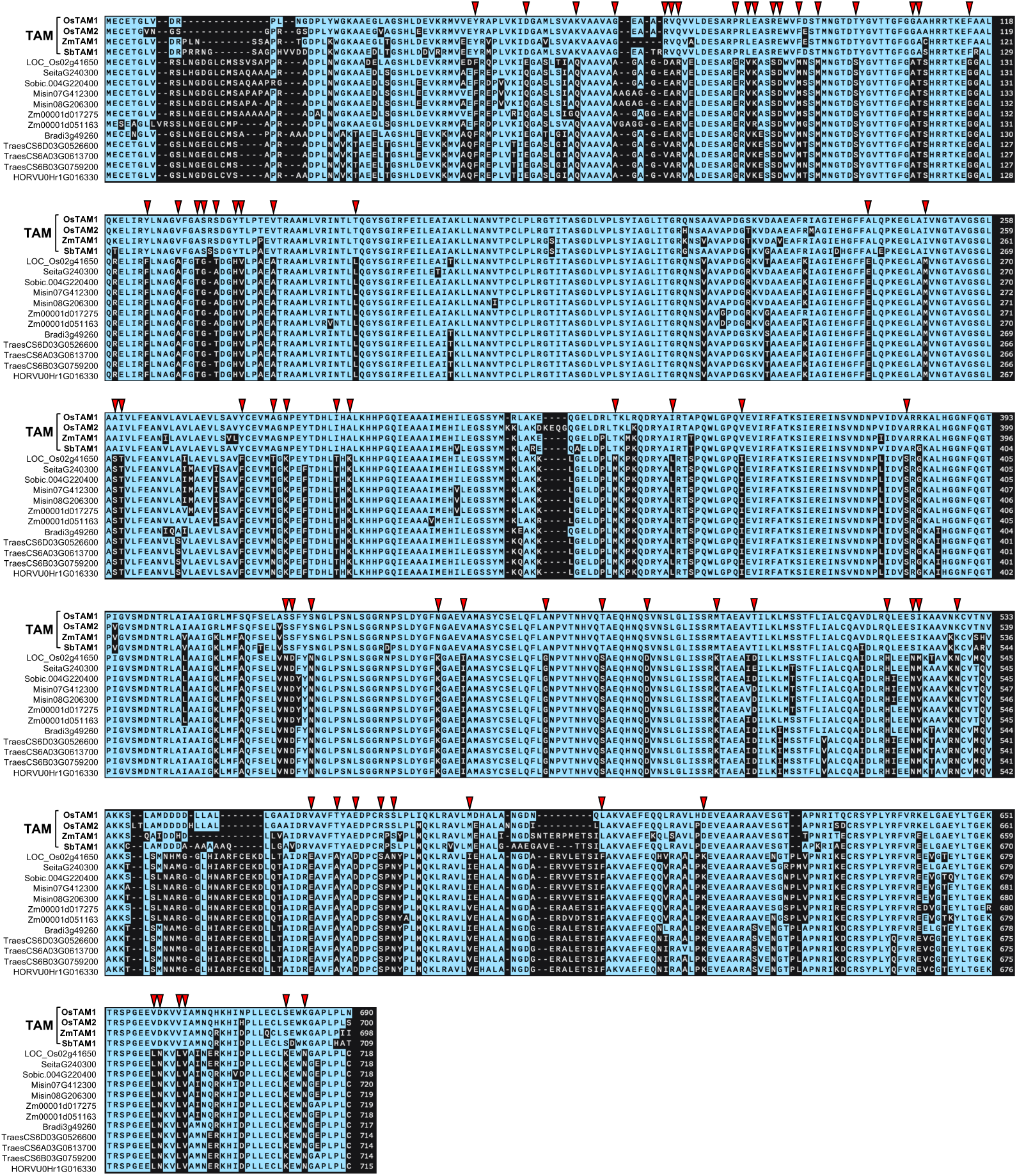
Multiple sequence alignment of four tyrosine aminomutase (TAM) and 12 phenylalanine ammonia-lyase (PAL) protein sequences from the sister clade. Adapted from Sakamoto et al. (2026). Amino acid residues identical to those at the corresponding positions in OsTAM1 are highlighted in blue. Residues unique to TAM sequences are indicated by red arrowheads.

**Table S1.** TAL/PAL and TAM/PAL catalytic efficiency ratios for PTALs and TAMs.

| Proteins | TAL/PAL | TAM/PAL | References |
|---|---|---|---|
| Maize PTAL | 1.2 | No TAM activity | Rösler et al. 1997 |
| Brachypodium PTAL | 2.1 | No TAM activity | Barros et al. 2016 |
| Sorghum PTAL | 0.486 | No TAM activity | Jun et al. 2018 |
| *E. monostachya* PTAL | 0.34 | No TAM activity | Takeda-Kimura et al. 2026 |
| *J. ascendens* PTAL | 0.54 | No TAM activity | Takeda-Kimura et al. 2026 |
| SbTAM1 | 15.3 | 8.9 | This study |
| OsTAM2 | 12.7 | 14.1 | This study |
| OsTAM1 | 78.7 | 231.5 | Walter et al. 2016b |
| ZmTAM1 | 0.45 | 1.6 | Sakamoto et al. 2026 |

**Table S2.**
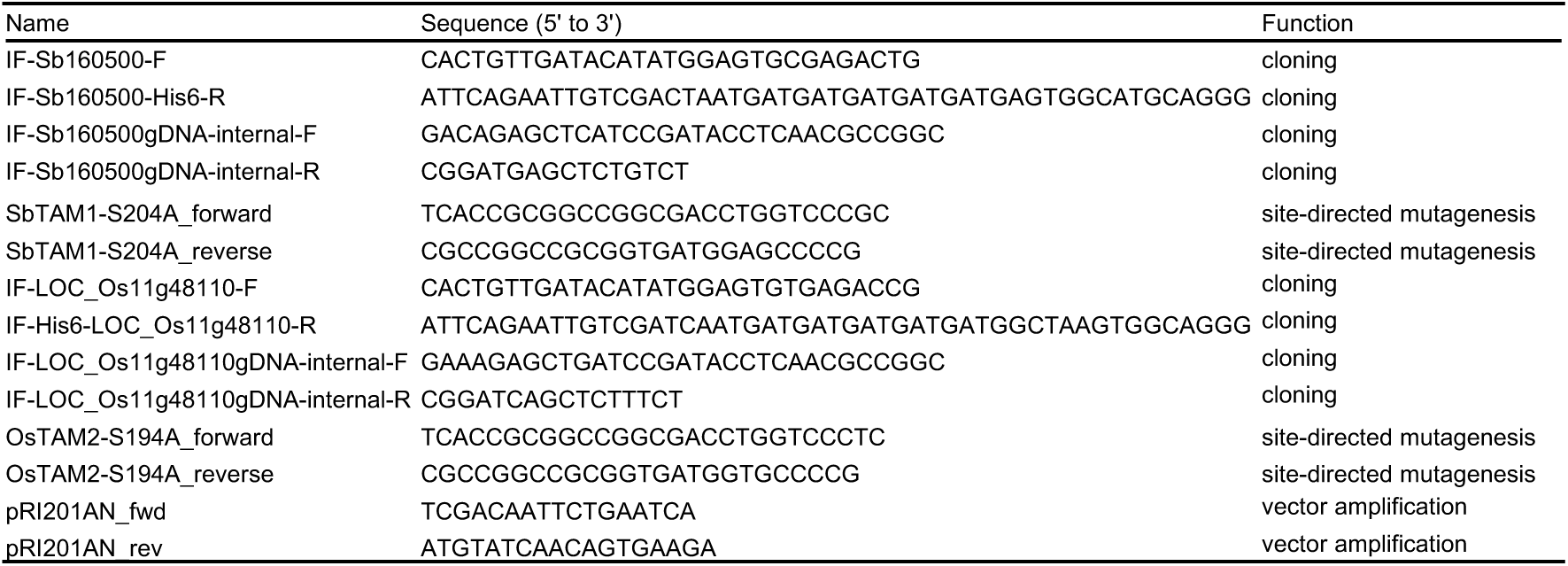
Primers used in this study.

